# Founder effects – the initiation of population dynamics

**DOI:** 10.64898/2026.11.29.770066

**Authors:** Andrea Scharf, Aaron M. Anderson, Walter Orion Kornfeld, Gabriel B. DiAntonio, Lydia Nugent, Gaibrial Nugent, Micklaus Garcia, Sophia Yang, Daniel L. Schneider, Kerry Kornfeld

## Abstract

Population dynamics is an emergent property built from the level of individuals; as individuals are born and die, the number, mass, and age structure of individuals in the population fluctuates. Population dynamics are central to some of the most serious and difficult problems faced by humanity, such as the accelerating extinction of species and loss of biodiversity. To understand how traits of individuals and their life course trajectories result in the emergent property of population dynamics, we utilized two tools: 1) A lab population system with the genetic model organism *Caenorhabditis elegans*; 2) An agent -based computational simulation that realistically models the lab population system. Here we focus on the initiation of a population in a new environment. This phase of population dynamics has many important implications, including reintroduction of species in the wild that are close to extinction. Here we demonstrate that two external factors are important for the initial behavior of the population - the number of animals that initiates the population, and the magnitude of the food in the environment, which establishes the steady state capacity of the system. To address how the traits of individual animals affect this process, we analyzed a loss-of-function mutation of the *daf-2* gene; the mutants take much longer to establish a population, and the first maximum peak number is lower. *daf-2* mutants display multiple defects, including changes in adult longevity, dauer formation, and egg laying. Using the simulation model, we analyzed virtual worms with some or all of these changes. This analysis suggests that defects in egg-laying and dauer formation are the key drivers of population dynamic changes displayed by the population of *daf-2* mutants. This study establishes rigorously how specific traits of individual animals contribute to the emergent property of population dynamics.

## Introduction

Biology can be conceptualized as levels of organization, with each level displaying emergent properties. Understanding these emergent properties typically requires an interdisciplinary approach, since the techniques used to characterize the parts are often distinct from those used to characterize the whole. Simple molecules combine to form macromolecules, such as DNA, which has the remarkable emergent property of self-replication. Macromolecules combine to form organelles, such as mitochondria, which can generate ATP from ion gradients. Organelles combine to form cells, and cells combine to form organs, such as the heart, which can pump blood through the body. Organs combine to form individuals, such as humans, who can read a document. At each level, the individual parts cannot perform the function of the whole, but somehow the function of the whole is engineered into the parts and their interactions. Understanding how parts of biological systems evolved to contribute to the function of the whole is one of the great challenges of modern biology. But there are levels of biological organization above individuals – the next level is populations, and the highest level is ecosystems. Population dynamics is an emergent property built from the level of individuals; as individuals are born and die, the age structure and number of individuals in the population fluctuates. Population dynamics are central to some of the most serious and difficult problems faced by humanity, such as the accelerating extinction of species (1–3) and loss of biodiversity (4), as well as the coming demographic shifts from longer human life spans (5–7). In light of these crises, it is important to determine general principles that drive population dynamics. Here we describe an innovative approach to understanding how traits of individuals and their life course trajectories result in the emergent property of population dynamics in the context of ecosystems.

Scharf et al (2022) laid the groundwork for an innovative new approach to this complex question by establishing two research tools (8): 1) A lab population system with the genetic model organism *Caenorhabditis elegans. C. elegans* is a free-living nematode worm that is a premier system for genetic and cell biological analysis of development and neuroscience. *C. elegans* is a challenging model for ecology, because its small size and soil habitat make it difficult to study in the wild (9–11). To link the well-established developmental and reproductive characteristics of this animal with population dynamics, Scharf et al (2022) established a laboratory population. Worms are cultured in 5 ml of media in a plastic tube, fed bacteria every 24 hours, and sampled periodically to assess the number of animals in the population. In a typical 100-day experiment, the worms establish a population in the first ∼25 days and then display oscillatory population dynamics for the next 75 days (8). The second tool that was developed is a computational simulation that realistically models the lab population system (Fig. 1A). An agent-based model was created in which worms are the agents and the environment is 5 ml of media with bacterial food. The simulation is based on the worm life cycle, and rules determine how much an animal eats and grows at each time step, when it matures into an adult, the reproductive schedule of egg laying, and the cause of death. The model is informed by lab measurements of individual worms so that agents behave like real worms (8). In the simulation, worms do not directly interact with each other through dauer pheromones or other mechanisms; however, all worms compete for a common food source, and thus they indirectly affect other worms by depleting the food supply.

**Figure 1:**
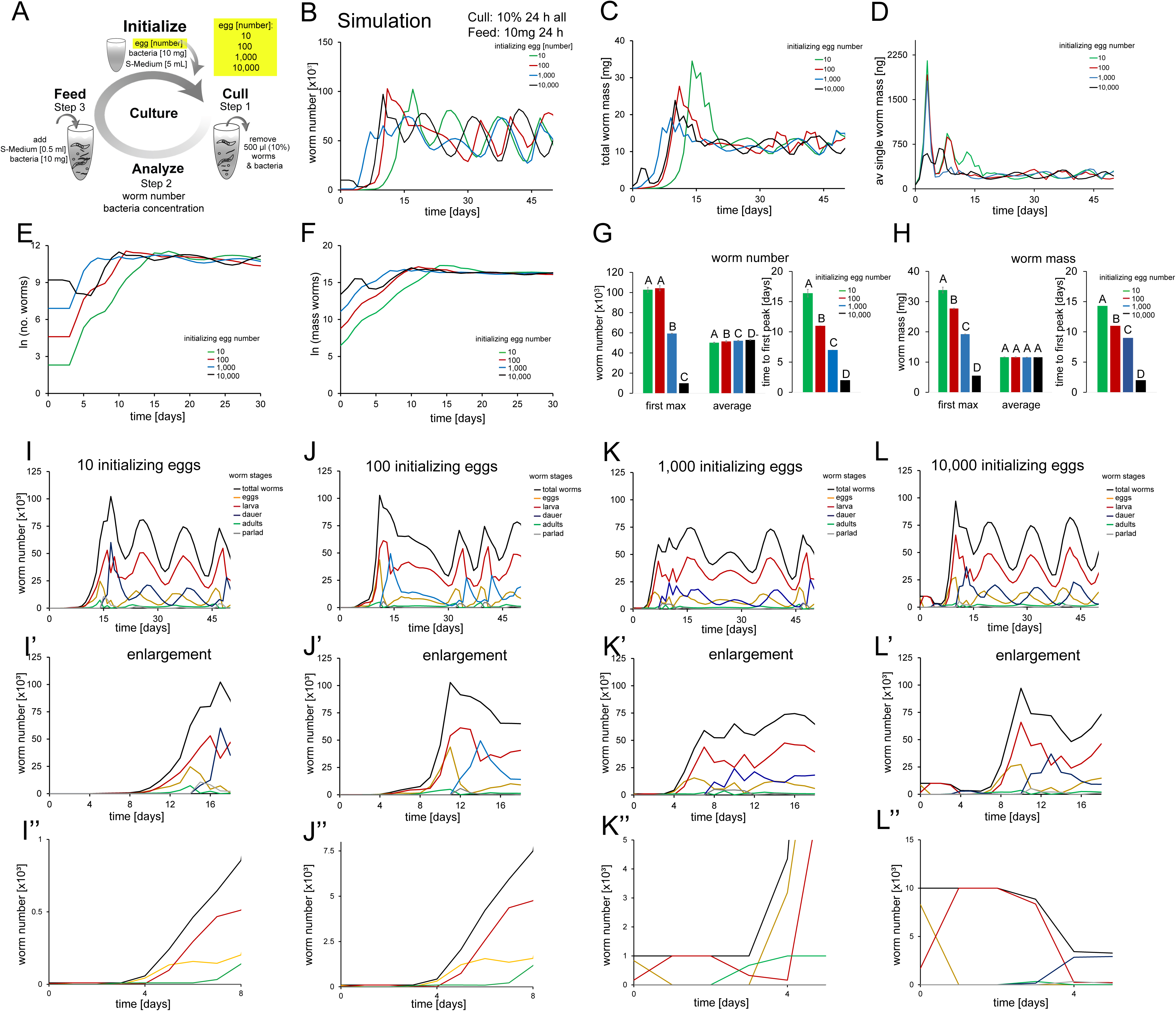
The initial number of eggs affects the first maximum population peak in the wormPOP simulation. Simulations were performed with wormPOP version 1.0. Culling was 10% of all stages every 24 hours. Feeding was 10mg bacteria every 24 hours. (A) A cartoon showing the methods for simulation and laboratory populations. Yellow highlight indicates that the variable in this Figure is the initial egg number (10–10,000) (Figure modified from S1 Scharf et al., 2022 (8)). (B) Total number of worms in simulated populations over time. Colors indicate initializing egg number. (C) Total mass of worms in simulated populations over time. Colors indicate initializing egg number. (D) Average mass of individual worms in simulated populations over time. Colors indicate initializing egg number. (E,F) Natural logarithm (ln) of the number or mass of worms over time. The inflection points from rising to plateau was used to estimate the time of the first maximum peak. In panels B-F, the line is the output of a single simulation run. (G,H) Bars are the average of 10 simulation runs, error bars are standard deviation. Panel G shows the number of worms at the first maximum peak, the average number of worms during the 100-day run, and the time from the start of the experiment to the first maximum peak of worm number. Panel H shows the total mass of worms at the first maximum peak, the average total mass of worms during the 100-day run, and the time from the start of the experiment to the first maximum peak of worm mass. Statistical test: One-way ANOVA followed by a Tukey’s post-hoc honest significant test (HSD); comparing any two values, the same letter indicates p>0.05 (not statistically different) and different letters indicate p<0.05 (statistically different). (I-L’’) Total number of worms (black), and total number of eggs (yellow), larva (red), dauer (blue), adults (green) and parlads (grey) over time. Initializing egg number is shown above. The total values are the same as panel B and equal to the sum of the five stages. The lines are the output of a single simulation run. The enlargements below I, J, K, and L illustrate stage progressions of populations prior to the first maximum peak.

Here we focus on the initiation of a population in a new environment. This is one phase of population dynamics which has many important implications. The establishment of a new population from a group of founder animals is important for the reintroduction of species in the wild that are close to extinction or for understanding how invasive species spread after being introduced into a new ecosystem. In these situations, the system begins in disequilibrium, because the initial number of animals is not the same as the eventual steady state population. The system gradually moves toward a new equilibrium where the size of the population conforms to the resources available. Using the laboratory population of *C. elegans* combined with the agent-based simulation, here we demonstrate that two external factors are important for the initial behavior of the population - the number of animals that initiates the population, and the magnitude of the food in the environment, which establishes the steady state capacity of the system. To address how the traits of individual animals affect this process, we analyzed a loss-of-function mutation of the *daf-2* gene. These mutants displayed strikingly different behavior compared to wild-type animals; the mutants take much longer to establish a population, and the first maximum peak number is lower. *daf-2* mutants display multiple defects, including changes in adult longevity, dauer formation, and egg laying (12–15). Using the simulation model, we analyzed virtual worms with some or all of these changes. This analysis suggests that defects in egg-laying and dauer formation are the key drivers of population dynamic changes displayed by the population of *daf-2* mutants. This study establishes rigorously how specific traits of individual animals and their external environment contribute to the emergent property of population dynamics.

## Results

### The number of animals that initiate a population influences the timing and magnitude of the first maximum peak of a simulated population

When a laboratory population is initiated with a relatively small number of founding individuals, the population displays an initialization phase and a maintenance phase (8). In the initialization phase, the worm population increases to a first maximum peak and then transitions to a more oscillatory phase. The behavior of the system represents a transition from disequilibrium to equilibrium in two ways: (1) The population begins with animals at a synchronized stage of development (egg), but it will transition to a population with desynchronized stages of development (16). (2) The population begins with a small number of animals, but it will transition to a steady state with a larger average population number determined by available food. To understand this transition, we analyzed how the initial number of worms influenced population dynamics. Simulations were performed with wormPOP version 1.0, which permits the user to specify the number of initializing eggs; we analyzed variability over 1000-fold (10, 100, 1000, and 10,000 eggs) (Figure 1A). We monitored worm populations using two distinct but related metrics: the total number of worms, and the total mass of worms (Fig. 1B-C). The number of animals is the standard metric for population dynamics, and it can be determined by a straightforward count of the animals in the population. However, this metric equates small, newly laid eggs with large adults. The total mass of worms can be calculated from the mass of each individual, a value that is tracked in wormPOP. This value is not readily available in the laboratory population or in wild populations, although in principle it can be estimated from the size of each individual.

To determine the time until the first population maximum, we analyzed the natural log (ln) of the worm number or mass (Fig. 1 E-F). In the case of worm mass, this value rises from the beginning as the generation #1 eggs hatch into larva that consume food and increase in mass. This value plateaus, and the time at the beginning of the plateau indicates the time of the first maximum peak. In the case of worm number, the natural log is initially approximately constant, and then at day 3 it begins to rise (or fall in the case of 10,000 worms). The rising value indicates the generation #1 worms have begun to reproduce, whereas the falling value indicates that some of the 10,000 animals in generation #1 have begun to die. To understand the progression of the population, we plotted the number of animals in each developmental stage: egg, larva, adult, dauer, and parlad (Fig. 1 I-L). To understand the transition from synchronized eggs to an unsynchronized, mixed stage population, we plotted the average single worm mass (Fig. 1D). After ∼day 17, this value settles into a steady state oscillation with an average value of ∼220 ng. However, over the first several days of the population, synchronized animals can drive this value as high as 2000 ng.

When the generation #1 population is initialized with 10 eggs, then these 10 individuals hatch into larvae and synchronously grow to adults that display a peak of single worm mass of ∼2000 ng on ∼day 3 (Fig. 1D,I). These 10 generation #1 individuals make eggs to start generation #2, which begins to desynchronize but still displays a peak of single worm mass of ∼800 ng at ∼day 8. Generation #2 adults make eggs to start generation #3, and the number of eggs steadily increases until ∼day 14 (Figure 1D,I). The population displays a peak of single worm mass of ∼600 mg at ∼day 13, and then the population transitions to full desynchronization by ∼day 17. The population first achieves the average population size of ∼50,000 animals on ∼day 14, but it continues to rise to a first maximum peak of ∼100,000 animals on ∼day 17 (Figure 1 C). Thus, the ratio of first maximum peak to average population size is ∼2, an indication of how far this starting population overshoots the steady-state population size. Figure 1G-H shows that populations initialized with 10 eggs displayed the longest time until first maximum peak considering worm number (∼17 days) or worm mass (∼17 days). The first peak was very high: ∼100,000 worms or ∼34 mg (Figure 1 B,C,G,H,I).

When the generation #1 population was initialized with 100 eggs, then these 100 individuals hatch into larvae and synchronously grow to adults that display a peak of single worm mass of ∼2000 ng on ∼day 3 (Fig. 1D,J). These 100 generation #1 individuals make eggs to start generation #2, which begins to desynchronize but still displays a peak of single worm mass of ∼800 mg at ∼day 9. Generation #2 adults make eggs to start generation #3; these eggs steadily increase until ∼day 10 before declining (Figure 1D,J). The population transitions to full desynchronization by ∼day 12. The population first achieves the average population size of ∼50,000 animals on ∼day 10, but it continues to rise to a first maximum peak of ∼100,000 animals on ∼day 11 (Figure 1B). Thus, the ratio of first maximum peak to average population size is ∼2, an indication of how far this starting population overshoots the steady-state population size. Compared to the population initialized with 10 eggs, the population initialized with 100 eggs displayed a reduced time until first maximum peak considering worm number (∼11 days) or worm mass (∼11 days). The first maximum peak had a similar number of worms (∼100,000) whereas the mass was reduced to ∼28 mg (Figure 1B,C,G,H,J).

When the generation #1 population is initialized with 1000 eggs, then these 1000 individuals hatch into larvae and synchronously grow to adults that display a peak of single worm mass of ∼1800 ng on ∼day 3 (Fig. 1D). These 1000 generation #1 individuals make eggs to start generation #2, which is already desynchronized. The population first achieves the average population size of ∼50,000 animals on ∼day 6, but it continues to rise to a first maximum peak of ∼60,000 animals on ∼day 7 (Fig. 1B,K). Thus, the ratio of first maximum peak to average population size is ∼1.2, an indication of how far this starting population overshoots the steady-state population size. Compared to the population initialized with 10 eggs, the population initialized with 1000 eggs displayed a reduced time until first maximum peak considering worm number (∼day 7) or worm mass (∼day 9). The first maximum peak had a lower number of worms (∼60,000) whereas the mass was reduced to ∼19 mg (Figure 1B,C,G,H,K).

When the generation #1 population is initialized with 10,000 eggs, then these 10,000 individuals hatch into larvae and synchronously grow, displaying a peak of single worm mass of ∼550 ng on ∼day 3, which is much lower than the previous cases (Fig. 1D). These 10,000 generation #1 individuals then begin to die, reducing the overall number to ∼3000 individuals by ∼day 4 (Fig. 1L). Thus, the starting number is the same as the first maximum peak, which is maintained for the first ∼3 days. Ater the first wave of death, the remaining animals initiate a population that achieves the average population size of ∼50,000 animals on ∼day 9 and continues to rise to a second maximum peak of ∼100,000 animals on ∼day 10. Compared to the population initialized with 10 eggs, the population initialized with 10,000 eggs displayed a reduced time until first maximum peak considering worm number (∼day 1) or worm mass (∼day 2). The first maximum peak had a reduced number of worms (∼10,000) whereas the mass was reduced to ∼5 mg (Figure 1B,C,G,H,L). In the case of 10, 100, or 1,000 initiating eggs, the starting number is smaller than the carrying capacity of the system. By contrast, in the case of 10,000 initiating eggs, the starting number exceeds the carrying capacity for synchronized adults, and the first change in population number is decline. A systematic exploration of the behavior of the system when it is initiated with an excess of animals is likely to be informative.

The average worm mass during the 100-day simulation was not significantly affected by the initializing egg number (Figure 1H, Supplemental Table S1), whereas the average number of worms displayed a slight but statistically significant difference (Figure 1G). When worms are calculated as the total mass, a clear and simple trend is observed; as the number of initialized eggs is increased, the time to the first maximum peak is progressively shortened, and the size of the first maximum peak is progressively reduced. When worms are calculated as the total number, the trend is similar; as the number of initialized eggs is increased from 10 to 10,000, the time to the first peak is shortened and the number of worms in the first peak is reduced.

Thus, in evaluating the transition from disequilibrium to equilibrium, the mass of the animals in the population provides a clearer picture than the number of animals. It is also notable that during the maintenance phase, the total mass of worms appears to fluctuate less than the total number of worms (Figure 1 B-C, Supplemental Figure S1). Thus, the mass of worms in the population appears to be more stable than the number of worms.

### The amount of food in the environment influences the timing and magnitude of the first maximum peak of a simulated population

To understand how the first maximum peak is affected by an environmental variable as opposed to an initializing variable, we analyzed the amount of bacterial food provided each day. Simulations were performed with wormPOP version 1.0, which allows the user to choose the amount of bacterial food and the feeding interval; we kept the feeding interval constant at 24h and analyzed variability in feeding amount over 20-fold (5, 10, 50, and 100 mg bacteria) (Figure 2A). All populations were initialized with 100 eggs, and we monitored the total number of worms and the total mass of worms.

**Figure 2.**
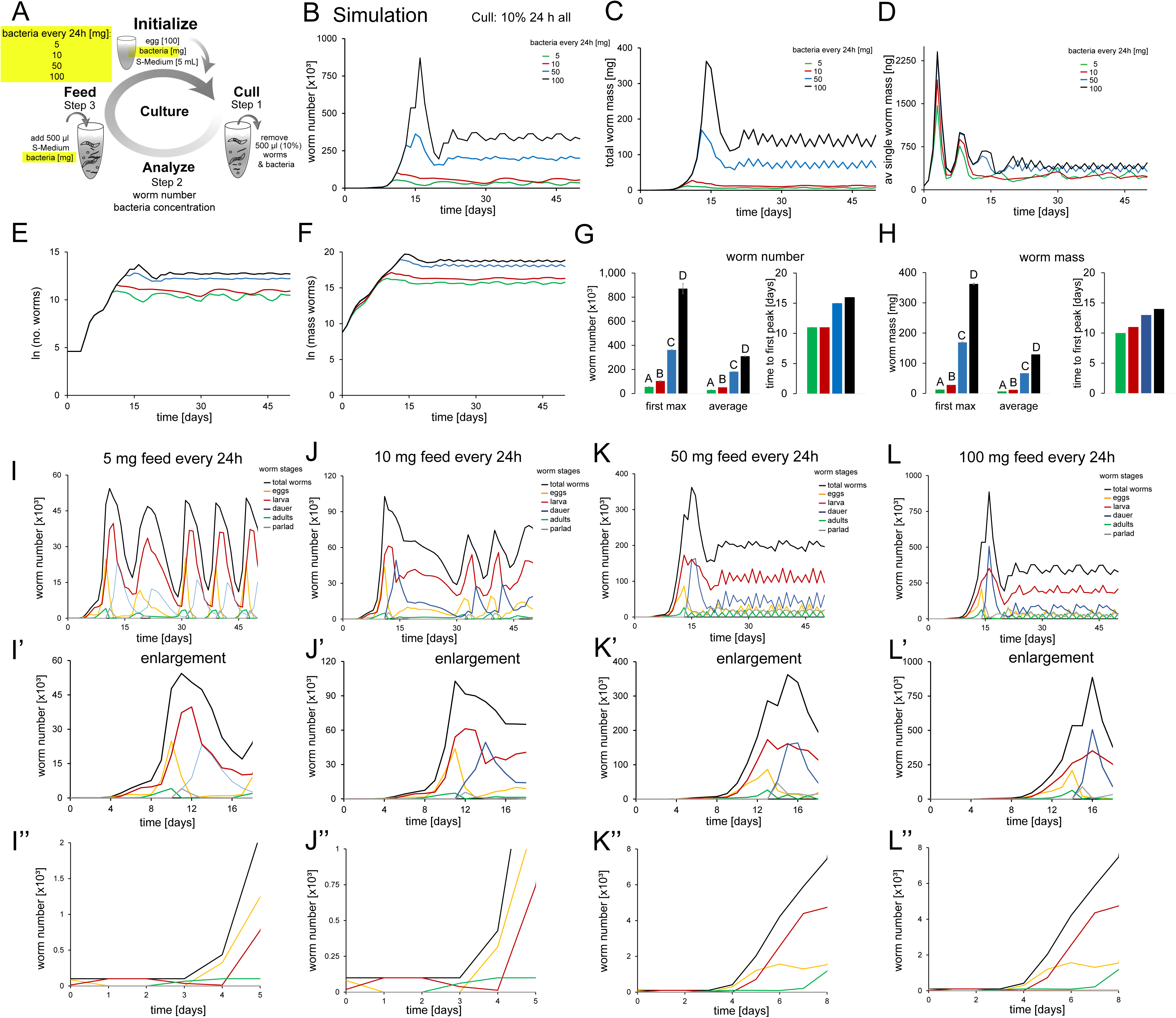
The level of feeding affects the first maximum population peak in the wormPOP simulation. Simulations were performed with wormPOP 1.0. Culling was 10% of all stages every 24 hours. Feeding amount was variable: 5, 10, 50, or 100 mg bacteria every 24 hours. (A) A cartoon displays the methods for the simulation and laboratory population (Figure modified from S1 Scharf et al.,2022 (8)). Yellow highlight indicates the variable in this Figure: the amount of bacteria used to initialize and maintain the culture (5, 10, 50, or 100 mg). (B) Total number of worms in simulated populations over time. Colors indicate bacteria every 24h. (C) Total mass of worms in simulated populations over time. Colors indicate bacteria every 24h. (D) Average mass of individual worms in simulated populations over time. Colors indicate bacteria every 24h. (E,F) Natural logarithm (ln) of the number or mass of worms over time. The inflection point from rising to plateau was used to estimate the time of the first maximum peak. In panels B-F, the line is the output of a single simulation run. (G-H) Bars are the average of 10 simulation runs, error bars are standard deviation. Panel G shows the number of worms at the first maximum peak, the average number of worms during the 100-day run, and the time from the start of the experiment to the first maximum peak of worm number. Panel H shows the total mass of worms at the first maximum peak, the average total mass of worms during the 100-day run, and the time from the start of the experiment to the first maximum peak of worm mass. Statistical test: One-way ANOVA followed by a Tukey’s post-hoc honest significant test (HSD); comparing any two values, the same letter indicates p>0.05 (not statistically different) and different letters indicate p<0.05 (statistically different). (I-L’’) Total number of worms (black), and total number of eggs (yellow), larva (red), dauer (blue), adults (green) and parlads (grey) over time. Feeding level is shown above in mg of bacteria. The total values are the same as panel B and equal to the sum of the five stages. The lines are the output of a single simulation run. The enlargements below I, J, K, and L illustrate stage progressions of populations prior to the first maximum peak.

In all four food conditions, the generation #1 eggs hatch into larvae and synchronously grow to adults that display a peak of single worm mass on ∼day 3 (Fig. 2B-D, I-L). The height of this peak is proportional to the feeding level: for 5, 10, 50, and 100 mg the value was ∼1500, ∼1900, ∼2300, and ∼2400 ng, respectively (Fig. 2D). All four conditions displayed a second peak for generation #2 animals at ∼day 8; the values were lower than the first peak but still proportional to the food amount. The two lower food values of 5 and 10 mg then settled into a steady-state oscillation starting ∼day 11, whereas the two higher food values of 50 and 100 mg displayed a third peak of synchronization on ∼day 13/14 before settling into a steady-state oscillatory pattern on ∼day 16 (Fig. 2D).

The population fed 5 mg per 24h increases steadily, first achieving the average population size of ∼30,000 animals on ∼day 10. Adults begin to die at ∼ day 10, indicating a shortfall of food (Fig. 2I), but the population continues to rise to a first maximum peak of ∼55,000 animals on ∼day 11 (Fig. 2B,E,I). Thus, the ratio of first maximum peak to average population size is ∼1.8, an indication of how far this starting population overshoots the steady-state population size. Populations fed 5 mg per 24h displayed the shortest time until first maximum peak considering worm number (∼11 days) or worm mass (∼10 days). The first maximum peak was very low: ∼55,000 worms or ∼12 mg worm mass (Fig. 2G,H).

When the feeding amount was doubled to 10 mg per 24h, the population first achieves the average population size of ∼50,000 animals on ∼day 10. Adults begin to die at ∼ day 11, indicating a shortfall of food (Fig. 2J), and at the same time the population rises to a first maximum peak of ∼104,000 (Fig. 2B,E,J). Thus, the ratio of first maximum peak to average population size is ∼2.1, an indication of how far this starting population overshoots the steady-state population size. Compared to the populations fed 5mg per 24h, the time until first maximum peak was similar considering worm number (∼11 days), whereas it was increased considering worm mass (∼11 days). The first maximum peak had an increased number of worms (∼104,000), and the mass was increased to ∼28 mg (Fig. 2G,H).

When the feeding amount was increased 10-fold to 50 mg per 24h, the population first achieves the average population size of ∼181,000 animals on ∼day 12 (Fig. 2B). Adults begin to die at ∼ day 13, indicating a shortfall of food (Fig. 2K), but the population continues to rise to a first maximum peak of ∼362,000 animals on ∼day 15 (Fig. 2B,E,K). Thus, the ratio of first maximum peak to average population size is ∼2, an indication of how far this starting population overshoots the steady-state population size. Compared to the population fed 5 mg per 24h, the time until first maximum peak was increased considering worm number (∼15 days) or worm mass (∼13 days). The first maximum peak had a higher number of worms (∼362,000), and the mass was increased to ∼170 mg (Fig. 2G,H).

When the feeding amount was increased 20-fold to 100mg per 24h, the population first achieves the average population size of ∼309,000 animals on ∼day 14. Adults begin to die at ∼ day 14, indicating a shortfall of food (Fig. 2L), but the population continues to rise to a first maximum peak of ∼871,000 animals on ∼day 16 (Fig. 2B,E,L). Thus, the ratio of first maximum peak to average population size is ∼2.8, an indication of how far this starting population overshoots the steady-state population size. Compared to the population fed 5mg per 24h, the time until first maximum peak was increased considering worm number (∼16 days) or worm mass (∼14 days). The first peak had a higher number of worms (∼871,000), whereas the mass was increased to ∼363 mg (Fig. 2G,H).

The average number of worms and the average worm mass during the 100-day simulation was significantly affected by amount of bacterial food provided each day (Fig. 2G-H). The average total worm number increased steadily from ∼30,000 at 5 mg food to ∼309,000 at 100 mg food. The average total worm mass also increased steadily from ∼12 mg to ∼363 mg. In the case of variable levels of feeding, a clear trend is observed considering either worm number or worm mass: as the amount of daily feeding increases, the first peak is delayed in time and increases in amount. It is also notable that during the maintenance phase, the total mass of worms fluctuates less than the total number of worms for 5 and 10 mg bacteria (Figure 2B,C,). Thus, the mass of worms in the population is more stable than the number of worms for lower bacterial concentrations.

Based on these observations, we predicted that the highest magnitude and most delayed first maximum peak would be generated by (1) the smallest number of starting animals and (2) the largest steady state food supply (Fig. 3I). To test this model, we performed a simulation with ten starting animals (smallest) and 100 mg bacteria per 24h (largest) (Fig. 3A-D). Compared to the population initiated with 10 animals and fed 10 mg per 24h, the time until first maximum peak was increased considering worm number (∼20 days) or worm mass (∼18 days). The first maximum peak had a higher number of worms (∼936,000), whereas the mass was increased to ∼430 mg. Compared to the population initiated with 100 animals fed 100mg per 24h, the time until first maximum peak was slightly increased considering worm number or worm mass. In addition, the first maximum peak had a higher number of worms or mass (Fig. 3F-G). These results are consistent with the model and indicate that the timing and the magnitude of the first maximum peak have a predictable relationship with the number of animals that initiate the population and the steady state food supply.

**Figure 3:**
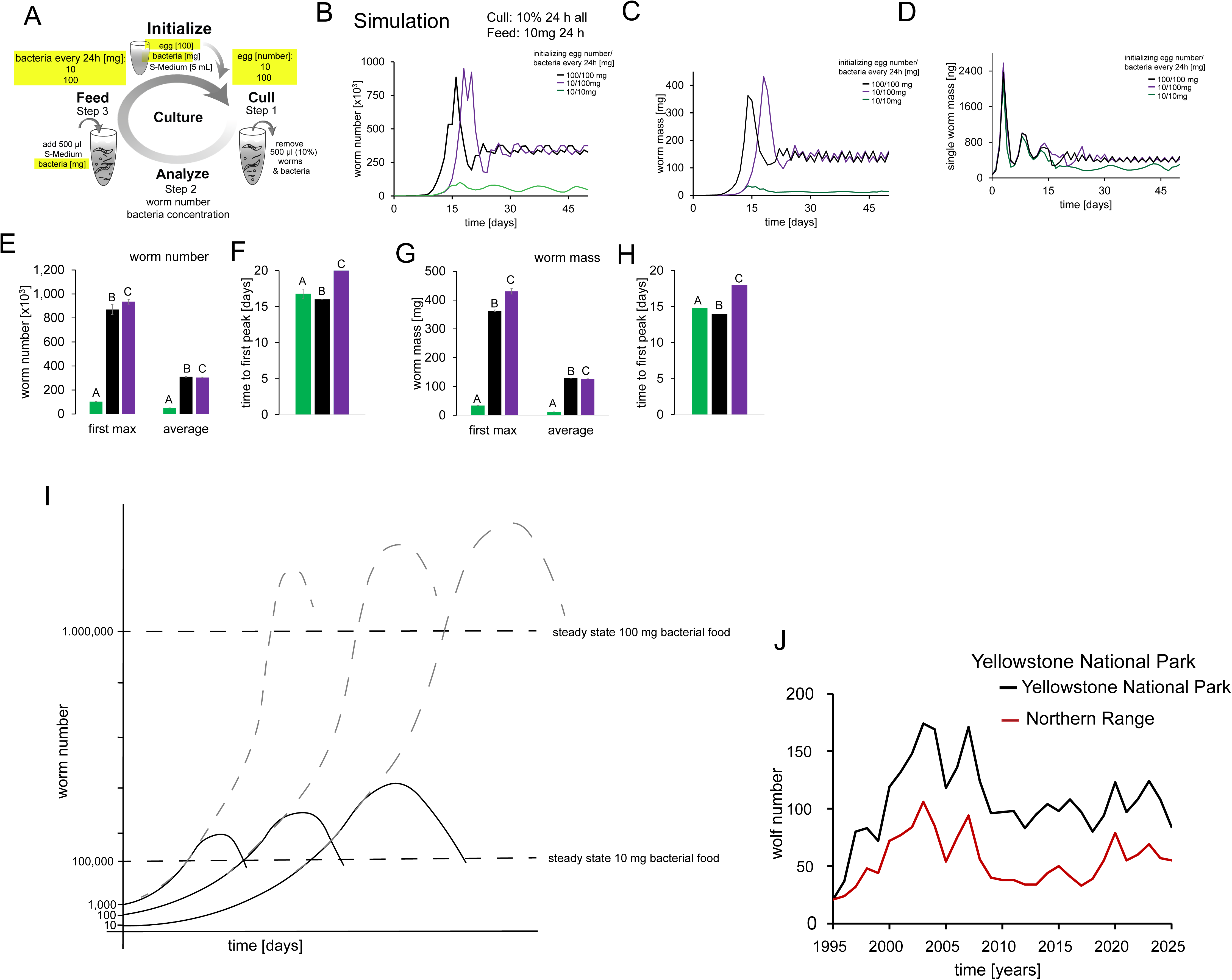
An integrated effect of starting animal number and feeding level on the first maximum population peak. Simulations were performed with wormPOP version 1.0. Culling was 10% of all stages every 24 hours. Feeding was 10 or 100mg bacteria every 24 hours. (A) A cartoon showing the methods for the simulation and laboratory population (Figure modified from S1 in Scharf et al.,2022 (8). Yellow highlight indicates that the variables in this Figure are the initial egg number (10 or 100) and the amount of bacteria used to initialize and maintain the culture (10 or 100 mg). (B) Total number of worms in simulated populations over time. Colors indicate initializing egg number and bacteria level. (C) Total mass of worms in simulated populations over time. (D) Average mass of individual worms in simulated populations over time. (E, F) Bars are the average of 10 simulation runs, error bars are standard deviation. Panel E shows the number of worms at the first maximum peak, the average number of worms during the 100-day run, and the time from the start of the experiment to the first maximum peak of worm number. Panel F shows the total mass of worms at the first maximum peak, the average total mass of worms during the 100-day run, and the time from the start of the experiment to the first maximum peak of worm mass. Statistical test: One-way ANOVA followed by a Tukey’s post-hoc honest significant test (HSD); comparing any two values, the same letter indicates p>0.05 (not statistically different) and different letters indicate p<0.05 (statistically different). (G) A cartoon illustrating the relationships between the initial number of eggs (10, 100, or 1,000), the level of bacterial feeding (10 or 100 mg), and the magnitude and the timing of the first maximum peak. (J) Total number of wolfs in parts in Yellowstone National Park and at the Northern Range of the Park since release in 1995/1996 (data: National Park Service (42–63).

### The timing and magnitude of the first maximum peak are affected by the initial number of eggs and the feeding amount in the laboratory population

The simulation is designed to be realistic because it is based on measurements of wild-type *C. elegans*. To determine if the simulation accurately predicts the behavior of the laboratory population, we varied the number of eggs used to initialize the population. To obtain precise and reproducible results, we performed 6-12 biological replicates of each condition. Because very small numbers of eggs sometimes fail to start a laboratory population, we utilized 100, 1,000, and 10,000 eggs. Figure 4A-C shows that cultures initiated with 100 eggs displayed an average time to first peak of ∼21 days, and the median number of animals at the time of the first peak was ∼100,000. When the number of eggs used to initiate the population increased 10-fold to 1,000, then the time to first peak was significantly reduced to ∼15 days (this trend was not statistically significant) and the median number of animals in the first maximum peak was slightly reduced to ∼95,000. When the number of eggs used to initiate the population was increased 100-fold to 10,000, then the time to first peak was significantly reduced to ∼10 days (this trend was not statistically significant) and the median number of animals at the time of the first peak was reduced to ∼85,000. Thus, in the laboratory population the number of eggs used to initiate the population affects the timing and magnitude of the first peak similar to the simulation: larger numbers of initializing eggs result in an earlier and lower first maximum peak, whereas smaller numbers of initializing eggs result in a later and higher first maximum peak.

**Figure 4.**
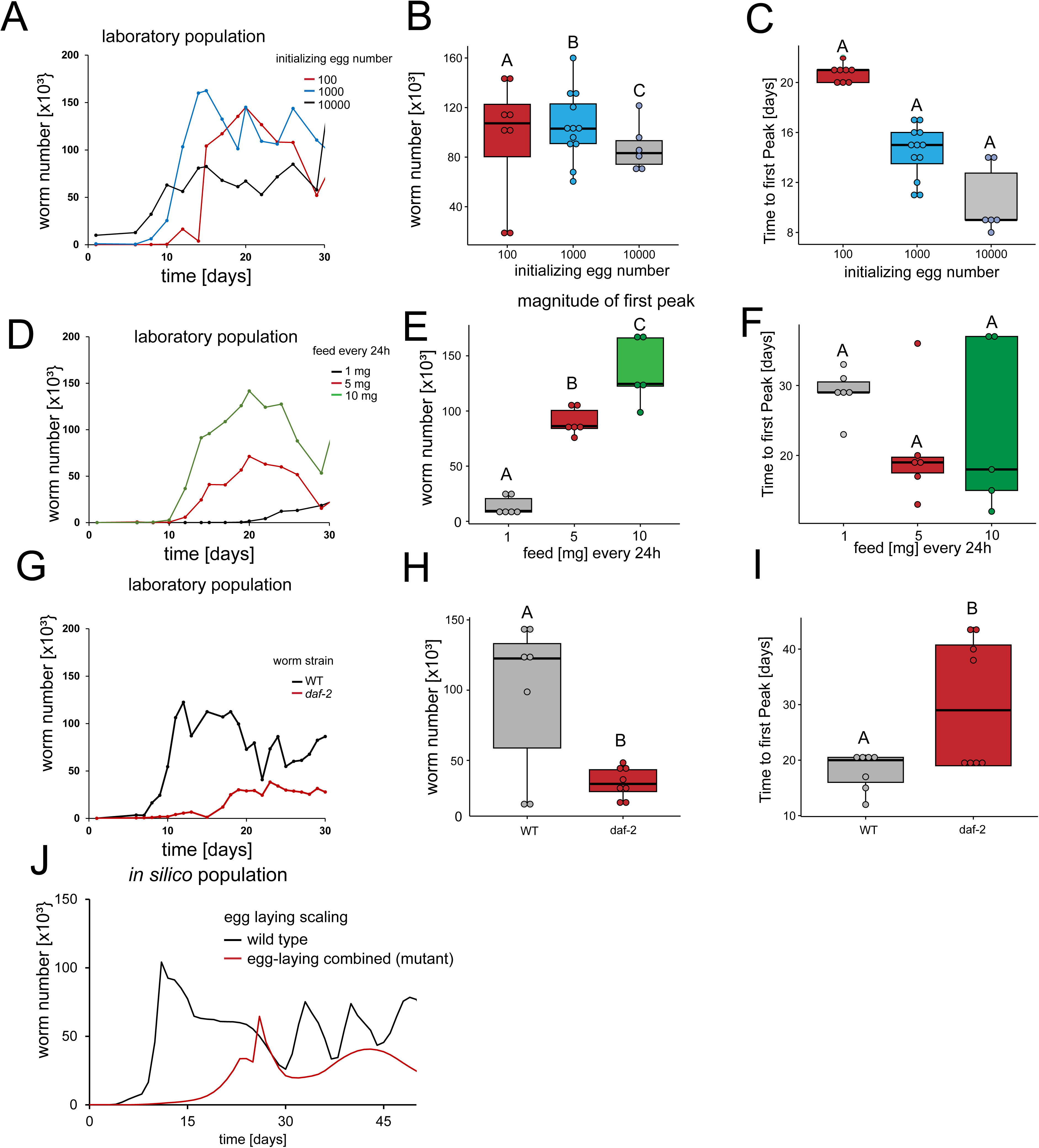
The initial number of eggs and the level of feeding affect the first maximum population peak in the laboratory population. (A-C) The laboratory population was initialized with 100 (red), 1000 (blue) or 10,000 (black) eggs. The population was fed 10 mg bacteria per day, culled at 10% per day, and maintained for 30 days. The number of animals was determined by counting aliquots of the culled sample. (A) Lines show the values from a single experiment. (B,C) Data points indicate the total number of worms at the time of the first maximum peak (B) and the time from the start of the population until the time of the first maximum peak (C) (100: n=4 experiments with total 8 populations, 1000: n=4 with total 12 populations, 10,000: n=3 with a total of 6 populations). Boxplot shows median, 25^th^ (Q3) and 75^th^ (Q1) percentile, whiskers show the datapoints up to 1.5x (Q3-Q1). Statistical test: One-way ANOVA followed by a Tukey’s post-hoc honest significant test (HSD); comparing any two values, the same letter indicates p>0.05 (not statistically different) and different letters indicate p<0.05 (statistically different). (D-F) The laboratory population was initiated with 100 eggs and fed 1 (black), 5 (blue) or 10 (green) mg bacteria per 24h. The population was culled at 10% per day and maintained for 30 days. The number of animals was determined by counting aliquots of the culled sample. (D) Lines show the values from a single experiment. (E,F) Data points indicate the total number of worms at the time of the first maximum peak (E) and the time from the start of the population until the time of the first maximum peak (F). (1mg: n=3 experiments with total 6 populations, 5mg: n=3 with total 6 populations, 10mg: n=3 with a total of 5 populations). Boxplot and statistics are described above. (G) The laboratory population was initialized with 100 eggs for wild type (black) or *daf-2(e1368)* (red). The population was fed 10 mg bacteria per day, culled at 10% per day, and maintained for >30 days. The number of animals was determined by counting aliquots of the culled sample. Lines show the values from a single experiment. (H, I) Data points indicate the total number of worms (H) at the time of the first maximum peak and the time from the start of the population until the time of the first maximum peak (I) (WT: n=4 experiments with a total of 7 populations, *daf-2(e1368)*: n=4 experiments with a total of 8 populations). Boxplot are described above. Statistical test: Welch’s t-test, two-tailed, the same letter indicates p>0.05 (not statistically different) and different letters indicate p<0.05 (statistically different). (J) Simulated populations with WT (black) and mutant (red) reproductive traits show similar delay and height of the first peak as *daf-2(e1368)* (detailed in Figure 7K).

To analyze how the amount of bacterial food provided each day influenced population dynamics, we performed 5-6 biological replicates of each condition. Because very large amounts of food sometimes inhibit growth of laboratory populations, we utilized 1, 5, and 10 mg bacterial food per day. Figure 4D-F shows that cultures fed 1 mg/day displayed an average time to first peak of ∼29 days, and the average number of animals at the time of the first peak was ∼14,000. When the amount of food was increased 5-fold to 5 mg/day, then the time to first peak was reduced to ∼21 days (this trend was not statistically significant) and the average number of animals at the time of the first peak was significantly increased to ∼90,000. When the amount of food was increased 10-fold to 10 mg/day, then the time to first peak was reduced to ∼24 days (this trend was not statistically significant) and the average number of animals at the time of the first peak was significantly increased to ∼140,000. Thus, in the laboratory population the amount of daily feeding affects the magnitude of the first peak like the simulation, with larger amounts of food resulting in larger first maximum peaks. The laboratory population did not display a statistically significant difference in the time until the first maximum peak; the simulation also did not display a difference in this value between 5 and 10 mg feeding levels (Fig. 2G).

### The timing and magnitude of the first maximum peak can be affected by the genotype of *C. elegans* in the laboratory population

One of the strengths of the *C. elegans* model system for analyzing population dynamics is the availability of a wide range of mutant strains. To determine how the genotype of the animals affects population dynamics, we analyzed the loss-of-function mutation *daf-2(e1368)* (12,15,17). The *daf-2* gene encodes a protein homologous to human insulin receptor, a receptor tyrosine kinase (17). Because this signaling pathway is used reiteratively during development, *daf-2* mutants display a variety of phenotypes including constitutive dauer formation (Daf-c), extended health span and lifespan, reduced peak fertility and extended overall fertility, and stress resistance (12–14,18,19). We cultured *daf-2(e1368)* animals in a standard laboratory population experiment that was initialized with 100 eggs, fed 10 mg bacteria/day, and culled at 10%/day. Wild-type worms were analyzed in parallel cultures. Figure 4G-I shows that these mutants were distinctly different from wild-type worms. The timing of the first peak was dramatically delayed from ∼day 18 for wild type to ∼day 30 for *daf-2(e1368).* The magnitude of the first peak was decreased from ∼96,000 animals for wild type to ∼35,000 animals for *daf-2(e1368).* These results suggest that the genotype of the animals can have a profound effect on population dynamics.

### Maximum adult lifespan did not influence the timing and magnitude of the first maximum peak

Our overall hypothesis is that traits of individuals specify the emergent property of population dynamics. The dramatic change in population dynamics caused by the *daf-2(e1368)* mutation supports this hypothesis. However, a mutation such as *daf-2(e1368)* is difficult to interpret because it causes many traits of the worm to be different, an effect known as pleiotropy. To investigate how the various changes caused by the *daf-2* mutation influence population dynamics, we analyzed virtual mutant worms that only have one of the changes caused by the *daf-2(e1368)* mutation and otherwise have the traits of wild-type worms. This approach exploits the capacity of the model to create virtual worms with any combination of traits. We first analyzed adult longevity. Wild-type *C. elegans* cultured in standard media conditions display a maximal adult lifespan of 30-40 days, whereas the *daf-2(e1368)* mutant displays an adult lifespan of 45-52 days (8,12,18,20). We generated virtual worms with the wild-type maximum lifespans of 40 days or mutant maximum lifespans of 60 and 90 days (Figure 5). We did not change any other traits of these worms, so these virtual worms do not exhibit pleiotropy. We confirmed in a single generation simulation with no culling or starvation that the virtual mutant worms displayed the expected individual survival curves (Fig. 5B). In a multiple generation simulation with varying levels of food, adult worms typically die of culling or starvation and rarely die of old age (Scharf, Mitteldorf, et al 2022). In a standard population dynamic simulation, these virtual mutant animals behaved like wild type – the time to first maximum peak and the magnitude of the first maximum peak were not significantly different comparing wild type and virtual mutants of 60 days and 90 days maximum lifespan (Figure 5C-D,E-F). Thus, increased adult lifespan displayed by *daf-2(e1368)* animals does not appear to be the cause of the change in the first maximum peak.

**Figure 5.**
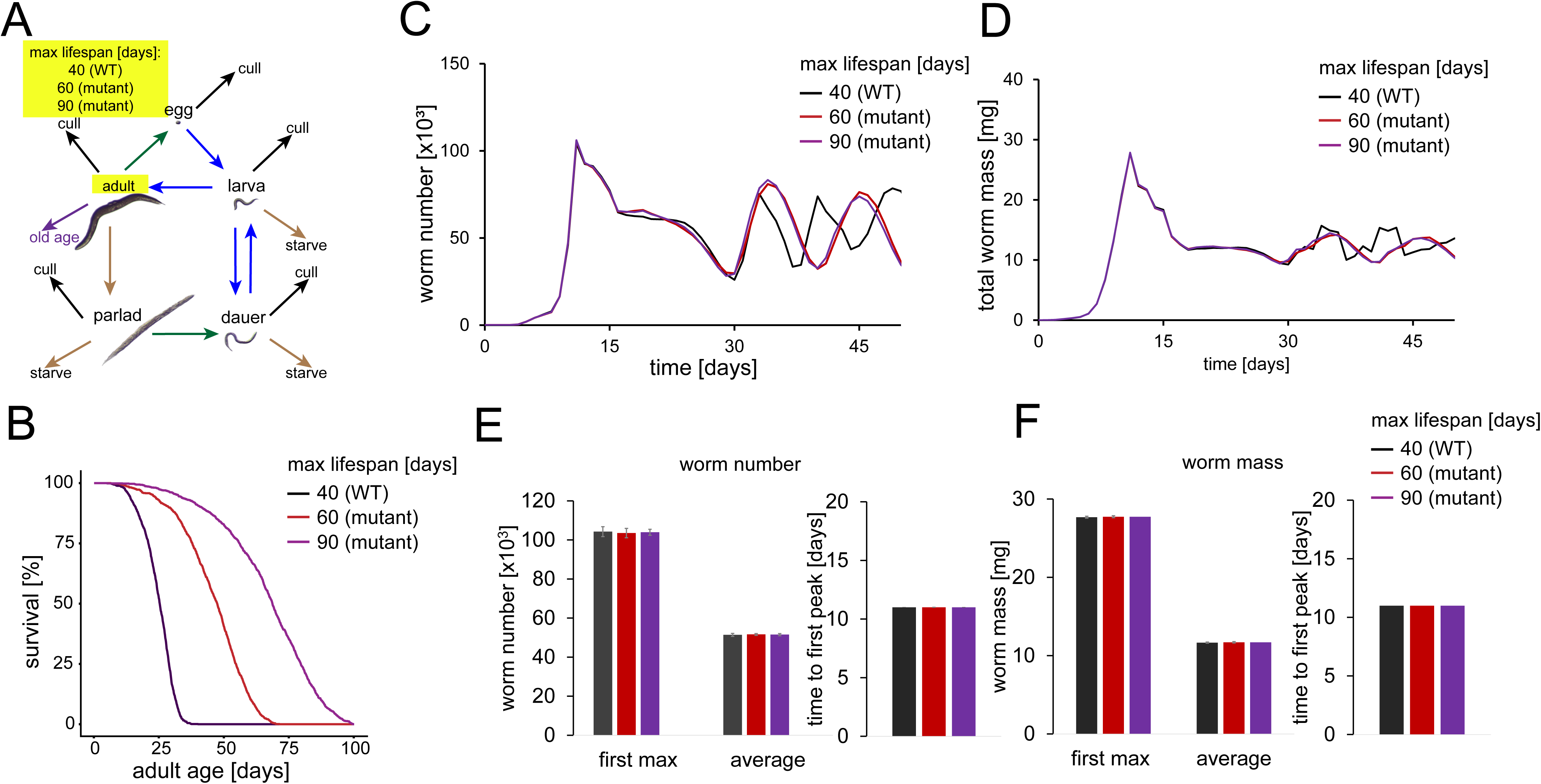
Maximum adult lifespan does not affect the first maximum population peak in a simulated population. (A) A cartoon showing the life cycle of *C. elegans* that is the basis for the simulation (Figure modified from 1G in Scharf et al., 2022 (8). Yellow highlight indicates that the variable in this simulation is the maximum lifespan of adult animals, a trait of adults (40 days for WT, 60 and 90 days for virtual mutants). Simulations were performed with wormPOP 1.0. (B) A survival curve displays the lifespan of individual animals in a simulation with constant bacterial food and no culling (N=10 simulations for each condition) (C-E) Populations were initiated with 100 eggs. Culling was 10% of all stages every 24 hours. Feeding was 10 mg bacteria every 24 hours. The lines are the output of a single simulation run. (C) Total number of worms in simulated populations over time. Colors indicate genotype. (D) Total mass of worms in simulated populations over time. Colors indicate genotype. (E,F) Bars are the average of 10 simulation runs, error bars are standard deviations. Panel E shows the number of worms at the first maximum peak, the average number of worms during the 100-day run, and the time from the start of the experiment to the first maximum peak of worm number. Panel F shows the total mass of worms at the first maximum peak, the average total mass of worms during the 100-day run, and the time from the start of the experiment to the first maximum peak of worm mass. Statistical test: One-way ANOVA followed by a Tukey’s post-hoc honest significant test (HSD); no statistically significant differences observed.

### Dauer entry and exit influence the timing and magnitude of the first maximum peak

We next analyzed the propensity of (1) larva to transition to the dauer stage (dauer entry) and (2) dauers to transition to the larval stage (dauer exit). Wild-type *C. elegans* cultured in standard media conditions with abundant bacterial food rarely enter the dauer stage, whereas the *daf-2(e1368)* mutant display significant number of dauer larva (12). Thus, these mutants display a dauer constitutive (Daf-c) phenotype. Dauer entry is normally controlled by the levels of food, dauer pheromone, and temperature (21,22). *daf-2* mutants have a defect in food perception and thus are more likely to enter dauer than wild type in any food concentration. In the wormPOP simulation, dauer entry is controlled by the level of food, which establishes a probability of entry, followed by a random number generator that provides a yes or no for each individual. wormPOP version 1.0 does not include temperature or dauer pheromone(8).

By changing the sensitivity to food, we can model virtual mutant worms that are more likely to enter dauer at any food concentration (Daf-c phenotype), although the entry of an individual is always a stochastic event. We generated virtual worms with the wild-type dauer entry food level of 0.25 mg or mutants with entry food levels of 10 or 20 mg (Fig. 6A). We did not change any other traits of these worms, so these virtual worms do not exhibit pleiotropy. We confirmed in a single generation simulation with no culling or starvation that the virtual mutant worms displayed the expected larva to dauer transition curves (Fig. 6B). In a standard population dynamic simulation, these virtual mutant animals behaved very different from wild type – the time to first peak was significantly delayed to 16 days for 10 mg and 21 days for 20 mg (Fig. 6C-D,J,L). The magnitude of the first peak did not display a clear trend considering the number of worms and displayed a slight trend toward higher values considering worm mass (Fig. 6I,J). Thus, animals that more easily enter dauer, which is a phenotype displayed by *daf-2(e1368)* mutants, display a change in the time to first maximum peak.

**Figure 6:**
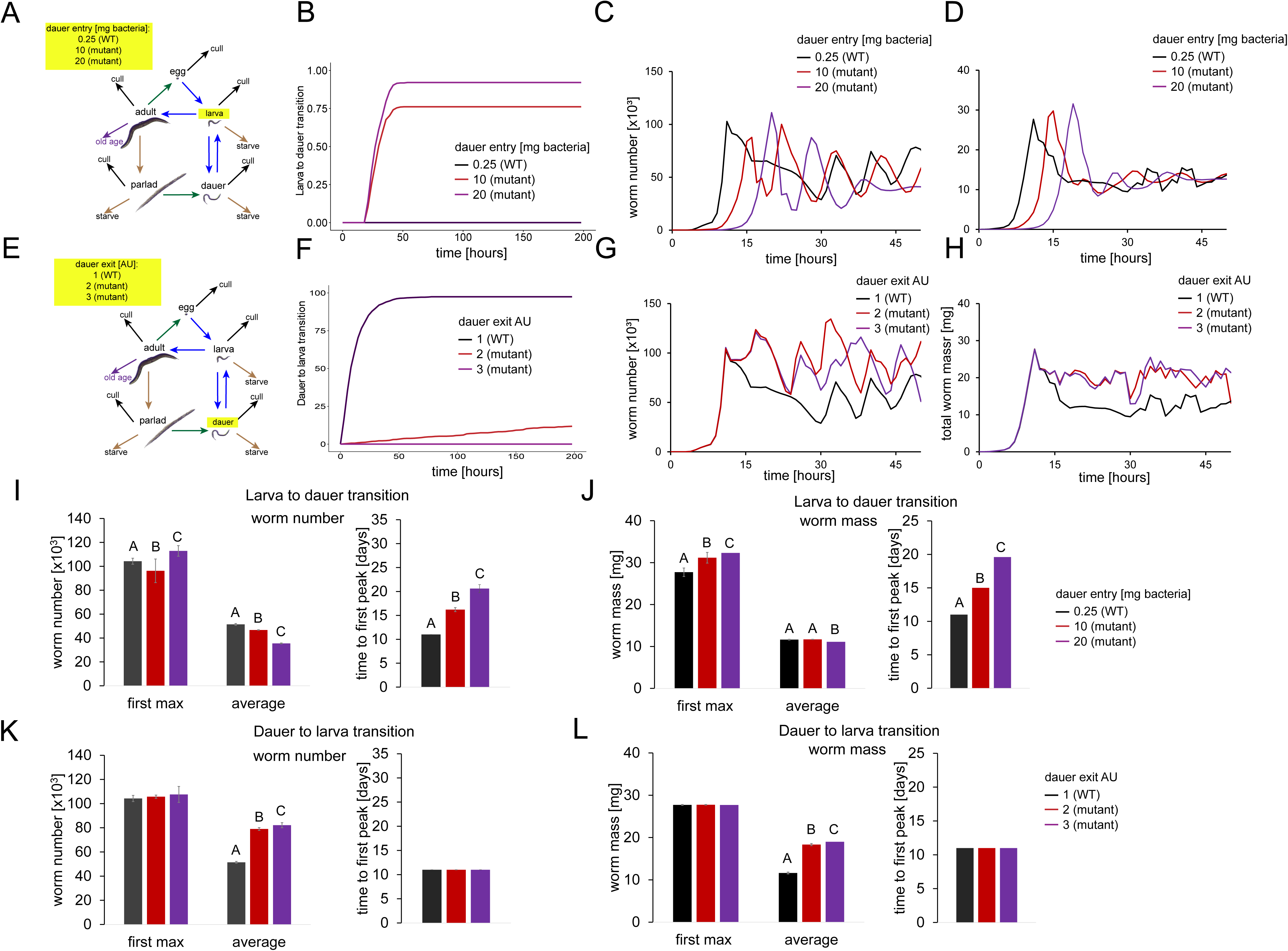
Dauer entry and exit affect the first maximum population peak in a simulated population. (A) A cartoon showing the life cycle of *C. elegans* that is the basis for the simulation (Figure modified from 1G in Scharf et al., 2022 (8). Yellow highlight indicates that the variable in this simulation is bacterial food levels that control larva to dauer transition (dauer entry), a trait of larva (0.5 mg for WT, 10 and 20 mg for virtual mutants). (B) A curve of dauer entry versus time of individual larva in a simulation with constant bacterial food and no culling (N=10 simulations for each condition x 100 animals). Colors indicate genotypes in all panels. (C) Total number of worms in simulated population over time. (D) Total mass of worms in simulated populations over time. (E) A cartoon showing the life cycle of *C. elegans* that is the basis for the simulation (Figure modified from 1G in Scharf et al., 2022 (8). Yellow highlight indicates that the variable in this simulation is bacterial food levels that control dauer to larva transition (dauer exit), a trait of dauer, expressed in arbitrary units (1 AU for WT, 2 and 3 AU for virtual mutants). (F) A curve of dauer exit versus time of individual animals in a simulation with constant bacterial food and no culling (N=10 simulations for each condition x 100 animals). (G) Total number of worms in simulated populations over time. (H) Total mass of worms in simulated populations over time. (I-L) Bars are the average of 10 simulation runs, error bars are standard deviation. Panels I and K, show the number of worms at the first maximum peak, the average number of worms during the 100-day run, and the time from the start of the experiment to the first maximum peak of worm number. Panels J and L show the total mass of worms at the first maximum peak, the average total mass of worms during the 100-day run, and the time from the start of the experiment to the first maximum peak of worm mass. Statistical test: One-way ANOVA followed by a Tukey’s post-hoc honest significant test (HSD); comparing any two values, the same letter indicates p>0.05 (not statistically different) and different letters indicate p<0.05 (statistically different).

Dauer larvae evaluate environmental conditions, and individual animals make the decision to exit the dauer stage and return to a growing larva based on the levels of food, dauer pheromone, and temperature (22,23). In the wormPOP simulation, dauer exit is controlled by the level of food, which establishes a probability of exit, followed by a random number generator that provides a yes or no for each individual. wormPOP version 1.0 does not include temperature or dauer pheromone. By changing the sensitivity to food, we can model virtual mutant worms that are less likely to exit dauer at any food concentration, although the exit of an individual is always a stochastic event. We generated virtual worms with the wild-type dauer exit food level of 1.0 AU or mutants with exit food levels of 2 or 3 AU (Fig. 6E). We did not change any other traits of these worms, so these virtual worms do not exhibit pleiotropy. We confirmed in a single generation simulation with no culling or starvation that the virtual mutant worms displayed the expected progressive reduction of the ability to exit dauer (Fig. 6F). In a standard population dynamic simulation, these virtual mutant animals behaved similar wild type – the time to first peak was around 11 days for 2AU and 3AU (Fig. 6G-H, K,L). The magnitude of the first peak was also similar comparing wild-type and these virtual mutants (Fig 6L). Thus, reduced ability to exit dauer does not appear to be the cause of the change in the first maximum peak.

### The egg laying schedule influences the timing and magnitude of the first maximum peak

Adult *C. elegans* hermaphrodites display an egg-laying schedule that is influenced by genotype and environmental factors, especially food. For wild-type, self-fertile hermaphrodites with abundant food, the total brood size is about 350 eggs with peak production at day 2 of adulthood and a steady decline until reproductive cessation on about day 7 (13,24–27). If less food is available, then these numbers are reduced (8); if no food is available, then hermaphrodites transition to the parlad stage (BAG of worms). *daf-2* loss-of-function mutations have two well-documented effects on the egg-laying schedule: (1) *daf-2* functions during larval development to promote formation of a robust gonad – in *daf-2(lf)* mutants, young adults have a small gonad and early stages of egg laying are reduced in number (12,13,28). (2) *daf-2* function in adults promotes rapid egg laying - *daf-2(lf)* mutants display delayed reproductive aging (13,29–31). The wormPOP simulation makes it possible to alter the egg-laying schedule in two ways that correspond with the changes in *daf-2(lf)* mutants. It is possible to control the magnitude of the egg laying curve, thereby creating virtual mutant animals that can make fewer eggs, similar to *daf-2(lf)* mutants. In addition, it is possible to control the duration of egg laying, creating virtual mutant animals that display an extended period of egg laying, also similar to *daf-2(lf)* mutants.

We generated virtual worms with the wild-type egg-laying duration level of 1.0 AU or mutants with egg-laying durations of 2 or 3 AU (Fig. 7A). We did not change any other traits of these worms, so these virtual worms do not exhibit pleiotropy. We confirmed in a single generation simulation with no culling or starvation that the virtual mutant worms displayed the expected increase in the duration of egg laying (Fig. 7B). In a standard population dynamic simulation, these virtual mutant animals behaved very different from wild type – the time to first peak was significantly delayed to 20 days for 2AU and 28 days for 3AU (Fig. 7C-D, M,N). The magnitude of the first peak was altered in a complex manner: considering worm number, the magnitude was reduced, but considering worm mass, the magnitude was increased. Thus, animals that have an extended period of egg laying can cause a change in timing and magnitude of the first maximum peak.

**Figure 7.**
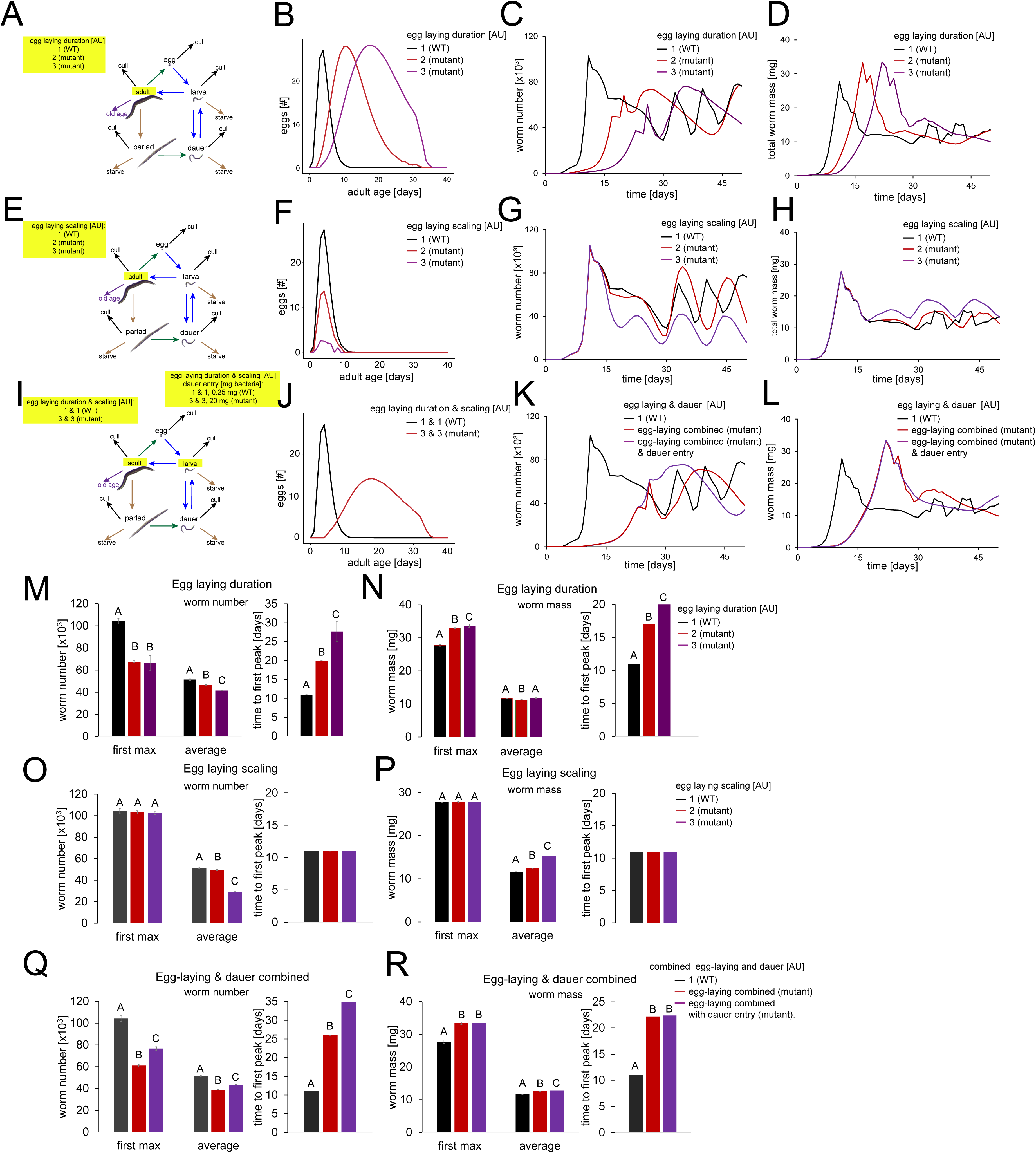
Egg laying magnitude and duration affect the first maximum population peak in a simulated population. (A) A cartoon showing the life cycle of *C. elegans* that is the basis for the simulation (Figure modified from 1G in Scharf et al., 2022 (8). Yellow highlight indicates that the variable in this simulation is the duration of egg laying, a trait of adults (1 AU for WT, 2 and 3 AU for virtual mutants). (B) An egg laying curve of individual animals in a simulation with constant bacterial food and no culling (N=10 simulations for each condition x 100 animals). Color indicates genotype in all panels. (C-D, G-H, K-L, M-R) Simulations were performed with wormPOP 1.0. Populations were initiated with 100 eggs. Culling was 10% of all stages every 24 hours. Feeding was 10mg bacteria every 24 hours. The lines are the output of a single simulation run. (C,G,K) Total number of worms in simulated population over time. (D,H,L) Total mass of worms in simulated population over time. (E) A cartoon showing the life cycle of *C. elegans* that is the basis for the simulation (Figure modified from 1G in Scharf et al., 2022 (8). Yellow highlight indicates that the variable in this simulation is the magnitude of egg laying, a trait of adults (1 AU for WT, 2 and 3 AU for virtual mutants). (F) An egg laying curve of individual animals in a simulation with constant bacterial food and no culling (N=10 simulations per condition x 100 animals). (I) A cartoon showing the life cycle of *C. elegans* that is the basis for the simulation (Figure modified from 1G in Scharf et al., 2022 (8). Yellow highlight indicates that the three variables in this simulation are the duration of egg laying, the magnitude of egg laying, and bacterial food levels that control larva to dauer transition (dauer entry). (J) An egg laying curve of individual animals in a simulation with constant bacterial food and no culling (N=10 simulations per condition x 100 animals). (M-X) Bars are the average of 10 simulation runs, error bars are standard deviation. Panels M, O, and Q show the number of worms at the first maximum peak, the average number of worms during the 100-day run, and the time from the start of the experiment to the first maximum peak of worm number. Panels N, P, and R show the total mass of worms at the first maximum peak, the average total mass of worms during the 100-day run, and the time from the start of the experiment to the first maximum peak of worm mass. One-way ANOVA followed by a Tukey’s post-hoc honest significant test (HSD); comparing any two values, the same letter indicates p>0.05 (not statistically different) and different letters indicate p<0.05 (statistically different).

We generated virtual worms with the wild-type egg-laying magnitude level of 1.0 AU or mutants with egg-laying magnitudes of 2 or 3 AU (Fig. 7E). We did not change any other traits of these worms, so these virtual worms do not exhibit pleiotropy. We confirmed in a single generation simulation with no culling or starvation that the virtual mutant worms displayed the expected decrease in the level of egg laying (Fig. 7F). In a standard population dynamic simulation, these virtual mutant animals behaved like wild type – the time to first peak and the magnitude of the first peak were not significantly different comparing wild type and virtual mutants with egg laying magnitudes of 2 or 3 AU (Fig. 7G-H, O,P). Thus, changing the magnitude of egg laying alone does not appear to be the cause of the change in the first maximum peak.

To examine the role of the egg-laying schedule in more detail, we analyzed virtual mutants that have two changes in egg laying: duration and magnitude. We generated virtual worms with the wild-type egg-laying magnitude level of 1.0 AU and duration level of 1.0 AU or mutants with egg-laying magnitudes 3 AU and duration level of 3 AU (Fig. 7I). We confirmed in a single generation simulation with no culling or starvation that the virtual mutant worms displayed the expected decrease in level and increased extension of egg laying (Fig. 7J). These animals have a more dramatic change to the egg laying schedule than animals with each change separately. In a standard population dynamic simulation, these virtual mutant animals behaved very different from wild type – the time to first peak was significantly delayed to ∼26 days (Fig. K-L, Q,R). The magnitude of the first peak was significantly lower comparing wild type and these virtual mutants. Thus, animals that have a combination of two changes to the egg-laying schedule display a change in timing and magnitude of the first peak.

Changes to the egg-laying schedule and the propensity to enter dauer both influence the first population peak. To investigate the relationship between these effects we created a virtual mutant with three different traits: dauer entry, egg-laying duration, and egg laying magnitude (Fig. 7I). We generated virtual worms with the wild-type egg-laying magnitude level of 1.0 AU, wild-type egg-laying duration level of 1.0 AU, and wild-type dauer entry food level of 0.25 mg; mutants had egg-laying magnitude level of 3 AU, egg-laying duration level of 3.0 AU, and entry food levels of 20 mg. These animals have changes in egg laying and dauer, so by definition they are pleiotropic. In a standard population dynamic simulation, these virtual mutant animals behaved very different from wild type – the time to first peak was significantly delayed to ∼35 days (Fig. 7K-L, Q,R). The magnitude of the first peak was significantly lower comparing wild type and these virtual mutants. Thus, animals that have a combination of multiple changes to the egg-laying schedule and dauer entry display a change in timing and magnitude of the first peak. Notably, this virtual mutant displayed a first peak similar to the *daf-2(e1368)* mutant (Fig. 4J).

## Discussion

### Wolves in Yellowstone versus worms in a flask

Humans are having a profound effect on the population dynamics of a vast number of plant and animal species on earth (4,32). A combination of habitat destruction, pollution, invasive species, and hunting have drastically reduced the populations of many wild plants and animals. Climate change, the latest disturbance, is accelerating these issues. It is documented that 935 of plant and animal species have already gone extinct (33), with many more estimated but not documented, and many more are close to the brink. Humans have also privileged certain domesticated species, such as wheat and cattle, that now have populations far greater than in the past (34). Because many large, charismatic species are close to extinction, intensive efforts have begun to preserve remaining members of these species and re-introduce them into the wild. Canids in North America are a good example. Efforts are underway to introduce Mexican wolves into their historic range in Arizona and red wolves into their historic range in North Carolina (35). Wolves were exterminated from the Yellowstone ecosystem in the 1920s (36); without the keystone predator, elk proliferated (36,37). In 1995 and 1996, 31 gray wolves were introduced into Yellowstone national park (38,39). These wolves have been intensively studied and provide a great resource for understanding species reintroduction in the wild (36–38,40,41). When wolves were reintroduced, elk were abundant prey, because the elk population had increased to about 18,000 by the 1990s (41). Wolves transitioned from the initiation with a small number of 21 animals to a to a peak population of about 170 animals (Fig.3J) (42–63). However, all those wolves ate a lot of elk, and the elk could not sustain their recent levels and decreased to about 5,000 animals with the keystone predator back in town. Then the population of wolves began to decline to come into equilibrium with the carrying capacity of the environment. The wolf population stabilized around 100 animals. (Fig.3J) (41–63). This well documented ecological case bears striking resemblance to the initiation of *C. elegans* into the laboratory population that was measured and simulated here. *C. elegans* also displays an initial logarithmic increase followed by a strong downturn as the number of animals exceeds the long-term carrying capacity.

Our studies have identified two factors that influence the initial population peak – the number of founding individuals and the level of food in the environment. When the initiating number of animals is very small, then the population takes longer to ascend to the first peak. Conversely, if the initiating number is large, then the transition to equilibrium occurs much quicker. When the amount of food in the environment is large, then it takes longer for the population to reach the first peak. Conversely, if the food levels are low, then the animals quickly reach the first peak. Thus, to achieve the largest first peak requires a small number of animals and a large supply of food; a small first peak occurs when there are a large number of starting animals and a small supply of food (Figure 3). Our results suggest that wolves in Yellowstone achieved such a high first peak because a small number were introduced into an abundant food environment.

The simulation can report on the number of worms and the mass of worms, whereas ecology studies, such as wolves in Yellowstone, typically only report the number of individuals. Although mass and number are often well correlated, this is not always the case. Notably, the steady state fluctuation of animal number is more extreme than the fluctuation of mass. These results suggest that mass is more constrained than number, and the fluctuations in number may exaggerate the instability of the system.

### Traits of individual animals influence the emergent property of population dynamics

Our overall hypothesis is that genetically encoded traits of individuals specify the emergent property of population dynamics. Traits that are likely to have major influences include larval growth rate, time to maturity, reproductive schedule, and adult longevity. *C. elegans* has the capacity to enter diapause at multiple stages of development, most notably the dauer larva. The ability to enter and exit diapause states is likely to have a significant effect on population dynamics. While this hypothesis seems reasonable, it is not simple to rigorously test. In principle, it requires the ability to change the traits of individuals and then determine how this affects population dynamics. In wild ecosystems, such as the wolf introduction into Yellowstone, this is just not possible. The founding population of wolves contained some genetic diversity, and each individual is undoubtedly distinct. However, observational studies that count the number of wolves cannot address how specific traits of individuals sculpt the population dynamics of the group. wormPOP was designed to address just that question. In the simulation, the traits of individuals are specified, and they can be systematically varied. Thus, it is possible to compare the simulated population dynamics of two virtual worms that differ only by a single trait. Furthermore, the laboratory population system allows the analysis of mutant worms from the vast collection of *C. elegans* mutant strains. Thus, we can directly measure the population dynamics of a mutant compared to wild type. Here we do this for the first time – measuring the population dynamics of the *daf-2* mutant compared to wild type. In relation to wolves, it is as if there were two examples of Yellowstone, and we could introduce wild-type wolves into one and mutant wolves into the second.

The population dynamics displayed by a loss-of-function *daf-2* mutant were strikingly different than wild type. The mutants took much longer to increase the population to the first peak, and the first peak was smaller than wild type. *daf-2* mutants have been studied extensively, and they display several different defects, including a propensity to enter the dauer diapause stage during larval development, a smaller gonad with reduced early progeny production and extended late progeny production, and an extended adult lifespan (12–14,28–31). This mutant is a classic example of a pleiotropic phenotype, where a single mutation in one gene causes a cascade of problems in multiple tissues and times. This is because the *daf-2* gene encodes a critical signaling protein that is used reiteratively during larval and adult life (17). While our laboratory population system established that the loss-of-function *daf-2* mutants display a different pattern of population dynamics from wild type, it does not establish which of the defects in the mutant contributes to this change. Because most *C. elegans* mutants display pleiotropy to some extent, this illustrates the challenge of determining how each individual trait influences population dynamics. To address this question, we used the womPOP simulation to systemically create virtual worms with only one altered trait. As we began to understand these, we combined multiple defects to analyze their interactions. Changing adult maximum longevity had little effect on the first population peak. By contrast, changing the egg-laying schedule had a significant effect, as did changing the propensity to enter and exit the dauer diapause state. By combining changes in egg-laying and dauer entry propensity, we created a virtual worm that closely resembles the behavior of the actual *daf-2* mutant. This analysis is proof of principle that population dynamics can be studied in mutant worms, and that pleiotropic phenotypes can be dissected using the wormPOP system.

## Methods

### *C. elegans* strains and cultivations

*C. elegans* strains Bristol N2 (wild type) and *daf-2(e1368)* were cultivated at 20°C and fed with *E. coli* OP50. Before each population experiment, eggs were isolated by exposing gravid adults to a bleach solution (2 ml NaOH, 4 ml NaClO, 4 ml H2O) (64).

### Computer simulations

Populations were simulated using wormPOP 1.0 (8) with varied parameters specific for each experiment. Besides the selected changed parameters as labelled in the figures, all other parameters were kept constant as described in (Scharf et al., (2022). All experiments were performed as laboratory experiments: After initialization, the populations were fed 1, 5, or 10 mg *E. coli* OP50 (as indicated) on day five followed by daily culling of 10% and refeeding of 1, 5, or 10 mg *E. coli* OP50 (as indicated). For experiments in Figure 1, we only varied the number of initializing worms (10, 100, 1,000, or 10,000). Feeding was 10 mg bacteria per day, and culling was 10% per day. For experiments in Figure 2, we initialized the populations with 100 eggs and varied the amount of bacterial feeding (5, 10, 50, or 100 mg bacteria per day). Culling was 10% per day. For Figures 5-7, we initialized the populations with 100 eggs, fed 10 mg bacteria per day, and culled 10% per day. We varied maximum adult lifespan, dauer entry and exit thresholds, and/or egg-laying behavior of virtual worms as indicated. For all conditions, ten independent simulations were conducted; selected populations were plotted, and summary statistics are the average from 10 independent simulations. To analyze the effects of changed maximum adult lifespan, dauer entry and exit behavior, and egg-laying behavior parameters on individual worms, we used the same parameters as in Figure 5-7 and simulated one generation of synchronized animals under different food environments as described in Scharf et al., 2022 (8).

### Laboratory populations

N2 or *daf-2(e1368)* populations were initialized with 100, 1,000, or 10,000 larvae in 5 mL S-medium including 1, 5, or 10 mg OP50 *E. coli* (as indicated). After initialization, the populations were fed 1, 5, or 10 mg *E. coli* OP50 (as indicated) on day five followed by daily culling of 10% and refeeding of 1, 5, or 10 mg *E. coli* OP50 (as indicated). Because populations are sensitive to culling in the first days of the experiment, we did not cull or feed on days 1-4 days, then fed but did not cull on day 5, and then fed and culled on day 6 and every subsequent day. To analyze the populations, we manually counted the number of worms in 5-50 µl samples using a dissecting microscope.

### Statistical analysis

All laboratory and computational data were analyzed in Excel Office 365 and/or Rstudio. Laboratory and simulated populations were plotted in Excel and statistically analyzed in Rstudio using a one-way ANOVA followed by a Tukey post-hoc test. Welch’s t-test was performed in Excel. All error bars show standard deviations.

### Data availability

Data will be available upon publication.

### Code availability

wormPOP1.0 is available on https://doi.org/10.5281/zenodo.5777302. Additional code used will be available upon publication.

## Acknowledgements

We thank Josh Mitteldorf for support with wormPOP 1.0 (8) and discussion, the Kornfeld lab for discussion and support and the Caenorhabditis Genetics Center (funded by NIH Office of Research Infrastructure Programs (P40 OD010440) for providing strains. This work was supported by the NIH grant R01 AG02656106A1 to K.K. The funders had no role in study design, data collection and analysis, decisions to publish or preparation of the manuscript.

---

**Supplemental Figure 1:**
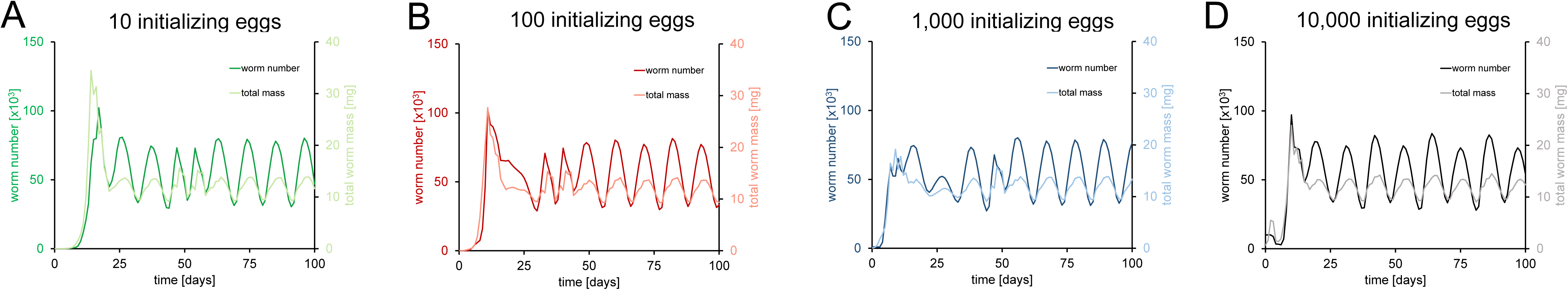
Comparison of the fluctuation of total worm number and total worm mass in the wormPOP simulation with different numbers of initial eggs. Simulations were performed with wormPOP version 1.0. Culling was 10% of all stages every 24 hours. Feeding was 10mg bacteria every 24 hours. (A-D) Total number of worms over time (left axis) and total mass of worms over time (right axis). Colors indicate initializing egg number. Similar simulation experiments are displayed in Figure 1, but here the simulation was 100 days. The fluctuations of worm number are more pronounced than the fluctuations of worm mass.

